# The Midas phenotype: Uncovering the genomic underpinnings of the coat colour difference in two closely-related primates

**DOI:** 10.64898/2026.12.17.774804

**Authors:** Aditya G. Pradhan, Prithviraj Uttarasili, Vivek P. Suranse, Muthuvarmadam S. Ram, Govindaswamy Umapathy, Anand Srivastava, K. Praveen Karanth

**Affiliations:** Centre for Ecological Sciences, Indian Institute of Science, Bangalore, Karnataka 560012, India; Molecular Biophysics Unit, Indian Institute of Science, Bengaluru 560012, India; Laboratory for the Conservation of Endangered Species, CSIR-Centre for Cellular and Molecular Biology, Uppal Road, Hyderabad 500007, India

**Keywords:** Golden langur, capped langur, primates, MC1R, phenotype evolution, GPCRs, coat colour

## Abstract

The genetic basis of coat colour variation in mammals has been extensively investigated. However, the molecular mechanisms governing coat colour divergence among closely related species occupying similar habitats remain underexplored. Capped langurs (*Trachypithecus pileatus*) and golden langurs (*Trachypithecus geei*) are two closely related sister primate species occurring in Southeast Asia. The Manas River acts as a geographical barrier separating them in Assam (India) and Bhutan. The two species can be easily distinguished due to the uniform golden coat colour of the golden langur, as opposed to the dorsoventral difference in coat colour in capped langurs. A candidate-gene approach leveraging genome-scale data was implemented to elucidate these underlying phenotypic differences in coat colour. Among the investigated candidates, the Melanocortin Receptor 1 (*MC1R*) gene, with **R**67**Q**, **T**137**A**, and **V**188**I** substitutions in sequenced representatives of golden langurs, was a promising candidate to explain the observed differences. These sites showed episodic diversifying selection in the golden langur *MC1R* gene. Molecular Dynamics (MD) Simulations further supported the functional role of these mutations in binding of MC1R to the G-protein β subunit, increasing binding energy, and thereby decreasing downstream cAMP signalling. These changes are proposed to increase the phaeomelanin-to-eumelanin ratio in golden langurs, granting them their unique phenotype.

## Introduction

Pigment-based fur colours in mammals are some of the most diverse and well-studied traits in the animal kingdom (Caro and Mallarino, 2020, Eizirik and Trindade, 2021, Hida et al., 2020, Hoekstra, 2006). Across many mammalian clades, closely related species that share similar habitats also share broadly similar coat colours (Caro and Mallarino, 2020). Convergent evolution has also led distantly related mammals in similar habitats to evolve similar coat colours, such as polar bears and Arctic hares (Caro, 2005, Caro and Mallarino, 2020, Manceau et al., 2010). Meanwhile, sister taxa inhabiting widely different habitats exhibit rapid, large changes in coat colour—such as between polar bears (*Ursus maritimus*) and brown bears (*Ursus arctos*), or between Arctic foxes (*Vulpes lagopus*) and red foxes (*Vulpes vulpes*) (Liu et al., 2014, Tietgen et al., 2021, Våge et al., 2005). However, it is unclear how such shifts in coat colour among closely related species occupying similar habitats have arisen. Understanding how these evolutionary shifts in colour arise requires examining the genetic and developmental pathways that determine mammalian pelage.

Fur colour is governed by two distinct biochemical and developmental mechanisms (Caro and Mallarino, 2020). The first mechanism involves regulating the type and density of hair pigmentation, which is often responsible for individual hair colour. Functional alterations in genes that contribute to this pathway could result in a near-uniform change in fur colour, as was seen in the melanistic leopards in Sri Lanka (Sooriyabandara et al., 2023) and India (Ghosh et al., 2025). The second mechanism involves altering the spatial distribution of pigment across the body during development, thereby determining pigmentation patterns on the fur. Changes in genes involved in this mechanism could potentially lead to colour aberrations as observed in king cheetahs (Kaelin et al., 2012) and pseudomelanistic tigers (Sagar et al., 2021).

At the cellular level, hair colouration depends on the relative ratio of two melanin compounds produced via melanogenesis: black/brown eumelanin and red/yellow phaeomelanin (d’Ischia et al., 2013, Hida et al., 2020, Ito et al., 2011, Bradley and Mundy, 2008). Several genes are known to be part of the melanogenesis pathway and are responsible for changing hair pigment composition; of these, the Melanocortin-1 Receptor (*MC1R*) gene is the most widely studied. *MC1R* encodes a transmembrane G-protein-coupled receptor (GPCR) that acts as a molecular switch (García-Borrón et al., 2005).

Binding of **α**-Melanocyte Stimulating Hormone (**α**-MSH; agonist) to MC1R triggers downstream signalling, activating eumelanin synthesis and manifesting a dark colour. Conversely, binding of Agouti Signalling Protein (ASIP; antagonist) blocks ɑ-MSH, suppressing this signalling cascade and directing the cell toward phaeomelanin production (García-Borrón et al., 2005, Suzuki, 2013, Wolf Horrell et al., 2016, Bradley and Mundy, 2008), consequently producing red/golden colour. Generally, gain-of-function *MC1R* mutations cause darker, eumelanic phenotypes, whereas loss-of-function mutations produce lighter, phaeomelanic pelage (Suzuki, 2013, Wolf Horrell et al., 2016). For example, in humans, high *MC1R* polymorphism and positive selection underlie variation in skin and hair colour across European and Asian populations (Harding et al., 2000, Kashyap et al., 2026, Rana et al., 1999).

High *ASIP* expression promotes phaeomelanin synthesis, so alternating *ASIP* expression during the hair growth cycle can produce alternating bands of phaeomelanin and eumelanin in individual hair, leading to agouti patterns that appear greyish-brown at the scale of the coat (Hoekstra, 2006). Low expression of *ASIP* on the dorsal side and high expression on the ventral side in mammals are associated with dorsoventral countershading (Hoekstra, 2006, Manceau et al., 2011, Vrieling et al., 1994). Often, loss-of-function mutations in *ASIP* can cause eumelanin production even in areas of high *ASIP* expression, leading to a loss of dorsoventral countershading and a uniform dark coat colour (Eizirik et al., 2003, Fontanesi et al., 2010, Ghosh et al., 2025, Kingsley et al., 2009). Meanwhile, loss-of-function mutations in *MC1R* can lead to phaeomelanin production in regions of low *ASIP* expression, resulting in a uniform golden or orange coat colour (Suzuki, 2013, Wolf Horrell et al., 2016). In addition to *MC1R* and *ASIP*, several other genes contribute to the regulation of hair pigment type and synthesis (Bradley and Mundy, 2008, Caro and Mallarino, 2020, Hida et al., 2020, Hoekstra, 2006). Regulatory or coding changes across any of these loci can generate stark shifts in coat colour, making the genomic basis of mammalian coat colour largely lineage- and case-specific.

Primates are among the most colourfully diverse orders of mammals, yet the underlying genetic architecture that determines this diversity is poorly understood (Bradley and Mundy, 2008). The diversity in primate hair colour results from distinct evolutionary processes that often act independently across body regions (Bell et al., 2021). Unlike humans, in which *MC1R* is highly polymorphic at the population level (Rana et al., 1999), *MC1R* in non-human primates is under strong purifying selection across species, indicative of a highly conserved function (Mundy and Kelly, 2003). Consistent with this functional constraint, many closely related Old World monkey radiations retain broadly similar coat colours across species—as seen among macaques or across most *Semnopithecus* langurs (Fooden, 1976, Groves, 2001a, Mittermeier and Wilson, 2013, Nag et al., 2011). Despite broad sequence conservation among primates, certain lineages are known to exhibit functional shifts. For example, New World Monkeys and lemurs are known to carry certain key functional mutations in MC1R (Mundy and Kelly, 2003), causing it to completely lose its ability to bind to ɑ-MSH while maintaining its ASIP binding (Haitina et al., 2007). In ruffed lemurs (*Varecia* spp.), a gain-of-function substitution (**E**94**K**) induces high basal activity, which should typically result in darker, eumelanin-based coat colour. However, because ɑ-MSH binding is absent, pigment synthesis in these taxa is governed solely by ASIP-mediated inhibition, suppressing this high intrinsic signalling, resulting in a phaeomelanic phenotype for *V. rubra* and an eumelanic phenotype for *V. variegata* (Haitina et al., 2007). Other exceptions include branch-specific positive selection with several changes in *Leontopithecus rosalia MC1R*, implicated in driving its golden coat colour (Mundy and Kelly, 2003), and six non-synonymous substitutions associated with lighter fur colour in the *Perodicticus* lineage in Lorisidae (Munds et al., 2021). These studies highlight that, although *MC1R* is broadly evolutionarily constrained in primates, *MC1R* sequence alterations do not directly correlate with most coat colour shifts. Rather, lineage-specific tweaks and potential alternative candidate genes drive the vast diversity of primate colouration.

An ideal system to investigate colour dynamics in closely related species is the recently diverged (∼650,000 years) sister-species pair: golden langurs (*Trachypithecus geei*) and capped langurs (*Trachypithecus pileatus*) [(Kuderna et al., 2023, Wangchuk et al., 2008, Karanth, 2008); Figure 1]. Capped langurs are widely distributed across Northeast India, Bhutan, Bangladesh, Northwestern Myanmar, and Southeast China. (Choudhury, 2014). The Manas River forms the western limit of Capped langur distribution in Assam (Choudhury, 2008, Wangchuk et al., 2008). Golden langurs are among the most range-restricted primates in South Asia, primarily confined to Western Assam and Central Bhutan (Choudhury, 1992, Wangchuk et al., 2008).

**Figure 1:**
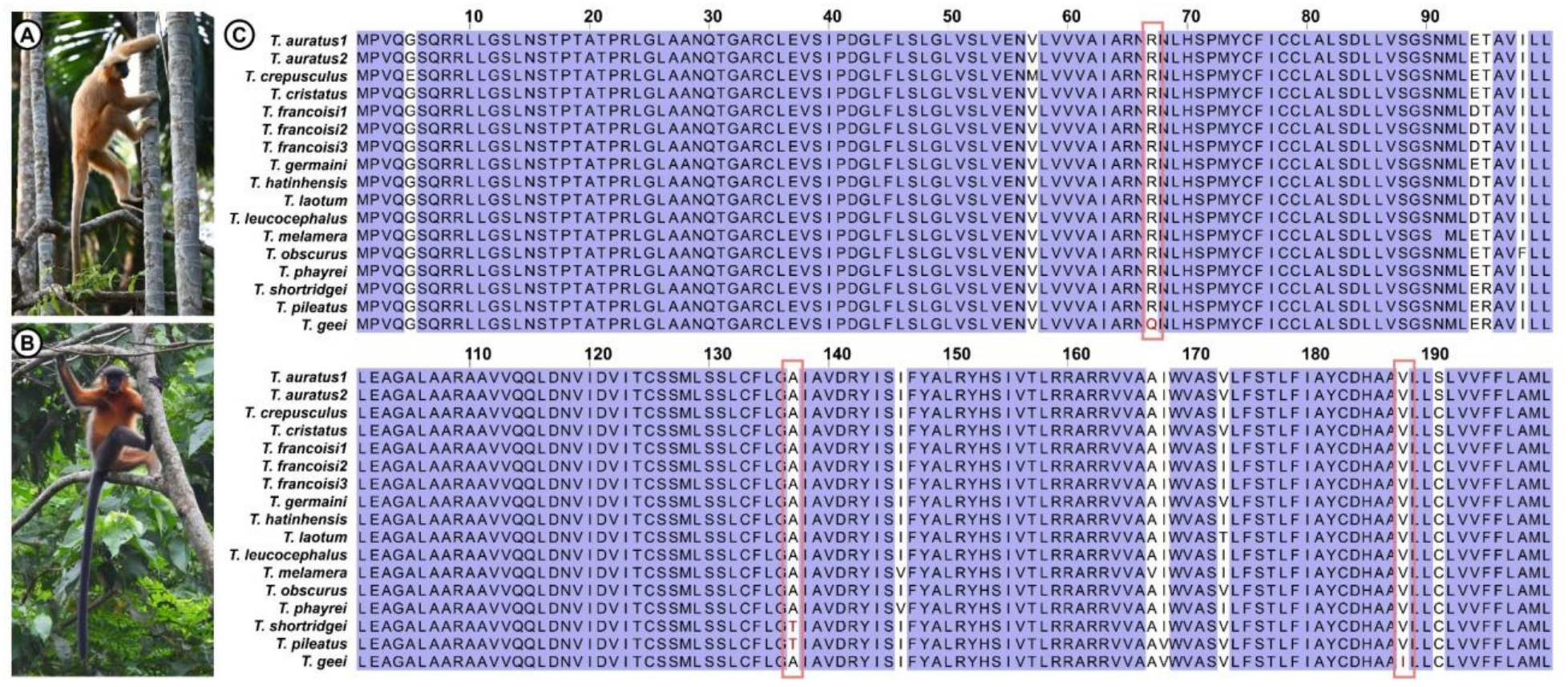
A) Golden langur (*Trachypithecus geei*), B) Capped langur (*Trachypithecus pileatus*), and C) Amino acid alignment for *MC1R* showing the three candidate sites (R67Q in *T. geei*, A137T in *T. pileatus* and *T. shortridgei*, and V188I in golden langur)

Interestingly, these two species were not reciprocally monophyletic in a mitochondrial tree (Ram et al., 2016), a concatenated nuclear tree (Arekar et al., 2021), and, most recently, in a nuclear whole-genome study (Kuderna et al., 2023). Additionally, they occupy similar habitats, particularly in Bhutan, where their ranges are separated by a river. Thus, golden langur could be a geographically isolated variant of capped langur rather than a distinct species. Regardless of the taxonomic validity of golden langur, these two species can be clearly distinguished by the difference in their coat colour. Golden langurs have a uniformly golden-to-cream coat colour throughout their bodies (phaeomelanic phenotype) (Choudhury, 1992, Wangchuk et al., 2008). Meanwhile, capped langurs show strong dorsoventral countershading, with a golden-to-cream belly (phaeomelanic), while the rest of the body is dark in colour (eumelanic), with some variation across their geographic range (Choudhury, 2014). To understand the genomic basis of this divergence in coat colour between Golden and Capped langurs, we screened gene sequences across the primate phylogeny to identify candidates that exhibit unique changes in golden langurs. Changes in the most promising candidate were further explored to detect signatures of selection and decipher their potential functional consequences.

## Materials and Methods

### Candidate gene identification from genomic datasets

18 candidate genes (Supplementary Table S1) linked to coat colour change were determined based on literature (Bradley and Mundy, 2008, Caro and Mallarino, 2020, Bannasch et al., 2020, Hédan et al., 2019, Van Buren et al., 2020, Peterson et al., 2023), and preliminary pathway/association network was constructed with STRING [Supplementary Figure S1; (Szklarczyk et al., 2023)].

Six genome VCF files for golden langur and one genome VCF file for capped langur were obtained from the genome dataset [Sample IDs: PD_0595, PD_0596, PD_0597, PD_0598, PD_0599, PD_0600 and PD_0603; (Kuderna et al., 2023)]. The genome VCFs were subsetted using the coordinates of the candidate genes with bcftools (Danecek et al., 2021). Consensus FASTA sequences for all candidate genes were obtained for all the genomes using the bcftools consensus command (Danecek et al., 2021).

### Variant identification and effect prediction

The sequences for the candidate genes for golden langur and capped langur were aligned using the MUSCLE algorithm (Edgar, 2004) in MEGA v7 (Kumar et al., 2016), and visually inspected to identify alignment inconsistencies. All variants in these sequences were tabulated (Supplementary Table S1), and the effect of each variant was evaluated using single-protein searches on SIFT [Sorting Intolerant From Tolerant; (Sim et al., 2012)] and ProtVar (Stephenson et al., 2024). SIFT uses a residue-conservation-based strategy to predict whether a mutation is tolerated or deleterious. A SIFT score above or below 0.05 is considered deleterious or tolerable, respectively. Protein sequences belonging to capped langur were considered the ‘wild type’ for SIFT. The sequences for each candidate, along with the observed variants in golden langur, were submitted with default parameters. ProtVar generates a Combined Annotation Dependent Depletion (CADD) score that integrates genome annotations to distinguish deleterious-like variants from benign variants observed in humans (Rentzsch et al., 2019), with higher scores indicating greater likelihood of deleteriousness. For ProtVar, the UniProt ID for the human homolog of each protein with the variations of interest was submitted to the server, along with the observed variations in golden langur. Based on these analyses, *MC1R* was identified as the most promising candidate. Therefore, all subsequent analyses are based on *MC1R* (see results).

### Dataset assembly and curation for MC1R

A dataset encompassing 327 primate MC1R nucleotide sequences was assembled for phylogenetic analyses (Supplementary File S1; Supplementary Table S3). The dataset comprised seven *MC1R* sequences from previously published genomes, 103 from the NCBI database, and 224 sequences from all previously published primate species (Kuderna et al., 2023), retrieved using the UCSC Table Browser (Karolchik et al., 2004). The MAF files retrieved from the UCSC Table Browser were converted to FASTA format using the Galaxy web server (2024).

### Phylogenetic reconstruction

The *MC1R* nucleotide dataset was aligned with MUSCLE (Edgar, 2004) implemented in MEGA v7 (Kumar et al., 2016), and the alignment was manually inspected for inconsistencies. A Maximum Likelihood tree was generated for the alignment using IQ-TREE3 v3.0.1 (Wong et al., 2026). The alignment was partitioned into three codon positions, and the optimal model was selected with ModelFinderPlus (Kalyaanamoorthy et al., 2017) within IQ-TREE3. The tree topology search leveraged a nearest-neighbour interchange heuristic (--bnni) and the node support for the topology was estimated with 1000 ultrafast bootstrapping replicates (Hoang et al., 2018). The gene tree was visualised with FigTree v1.4.4 (Rambaut, 2018).

### Nucleotide Conservation scores

The *MC1R* alignment and primate *MC1R* gene tree were used to compute a neutral model using the phyloFit tool from the PHAST (PHylogenetic Analysis with Space/Time models) suite (Hubisz et al., 2011, Pollard et al., 2010). Based on the IQ-TREE3 best-fit model results, the REV model with 4 rate categories (nrates=4) was used for phyloFit. Polytomies from the gene tree were resolved by deleting nodes using Archaeopteryx (Han and Zmasek, 2009).

PhyloP from the PHAST suite (Hubisz et al., 2011, Pollard et al., 2010) was used to evaluate evolutionary conservation and acceleration at each nucleotide position in the alignment using the previously computed neutral model under three distinct statistical frameworks viz., GERP-like scores, which estimate “rejected substitutions” per nucleotide position relative to neutral expectations (Cooper et al., 2005, Pollard et al., 2010); Likelihood Ratio Test (LRT) scores, which compare the neutral model against an alternative model with a free rate parameter using asymptotic ***χ***2 distribution p-values (Pollard et al., 2010). The LRT scores were also calculated separately for each nucleotide position in the alignment of the golden-capped langur subtree to detect potential lineage-specific evolutionary rate shifts.

### Evaluating evolutionary conservation of amino acids

The amino acid sequence alignment for the MC1R dataset was generated by translating the nucleotide sequences using MEGA v7 (Kumar et al., 2016). The ConSurf web server was used to generate the conservation scores (Ashkenazy et al., 2016), using the translated nucleotide alignment and gene tree as input. The Bayesian method was used to calculate conservation scores, and an automatic model search was performed to identify the best evolutionary substitution model. The PDB structure 7F4D was provided as a reference. The ConSurf scores obtained for each residue were mapped onto a one-to-one threaded MC1R structure for golden langurs modelled with Phyre2 (Powell et al., 2025).

### Determining the regimes of selection on MC1R

The nature of selection pressure underpinning the evolution of the *MC1R* gene was determined using maximum likelihood-based site and branch-site models tested with CodeML binaries within the PAML package v4.10.10 (Yang, 1997, Yang, 2007), while the EasyCodeML wrapper (Gao et al., 2019) was used for executing the analysis. The ratio of non-synonymous to synonymous substitutions (dN/dS, also denoted as ‘ω’) was estimated to assess selection. The values ω<1, ω=1, and ω>1 indicate negative selection, neutral evolution, and positive selection, respectively. For the site models (Model=0, NSSites=7 and 8), the nested M7 (permitting ω≤1) and M8 (like M7 with an additional class of ω>1) were tested. Subsequently, a Likelihood Ratio Test (LRT) was performed for the two alternative hypotheses to evaluate significance. The amino acid sites evolving under positive selection were identified using the Bayes Empirical Bayes (BEB) algorithm (Yang et al., 2005), considering only sites with a posterior probability above 0.95.

Similarly, for the lineage-specific selection, the Branch-site model A (Model=2, NSSites=2) was used. The test branches (golden-capped subtree) were marked as foreground, and the analysis was performed using two modes representing two hypotheses: constrained (ω=1; null) and unconstrained (ω as a free parameter; alternative). The significance was evaluated by performing an LRT test.

### Selection tests using the HyPhy package (Hypothesis Testing using Phylogeny)

In addition to PAML, site- and branch-level selection was estimated with Fast Unconstrained Bayesian AppRoximation [FUBAR; (Murrell et al., 2013) and Mixed Effects Model of Evolution [MEME; (Murrell et al., 2012)] implemented within HyPhy 2.5.101 (Kosakovsky Pond et al., 2020, Pond et al., 2005).

FUBAR tests for site-wise pervasive effects of selection using a Bayesian inference framework. The analysis was performed using a 50-point rate grid, retaining zero-length branches and disabling non-zero-rate filtering.

Episodic positive/diversifying selection was tested with MEME at both the site and branch levels (golden-capped subtree marked), with synonymous rate variation, 100 bootstrap resamples, ambiguous state imputation, standard numerical precision, and support for double- and triple-nucleotide substitutions.

### Understanding the effects of mutations on amino acid properties using TreeSAAP

The selective effects of mutations in golden langur on 31 biochemical and structural amino acid properties were statistically tested using the TreeSAAP program (Woolley et al., 2003). The REV model was used (α fixed to zero), and eight categories were used in calculations. The percentage of ambiguous codons that may be over valid codons was set to 0.5. The *MC1R* nucleotide alignment and gene tree were used for this analysis. Pairwise comparisons between golden langur and capped langur sequences were used to understand changes in amino acid properties.

### Tests for co-evolution within the *MC1R* gene

To test whether the mutations of interest are co-evolving with each other or have any other co-evolving sites associated with them in *MC1R*, two tests of co-evolution were used. The Bayesian Graphical Model (BGM) (Poon et al., 2007) was run on the DataMonkey2.0 server (Weaver et al., 2018) using the nucleotide alignment and its gene tree for primates. The analysis was run on four chains, with a chain length of 100,000, a burn-in of 10,000 samples, and 100 samples drawn from each chain. PHACE (Phylogeny-Aware Detection of Molecular Co-Evolution) was also used to test for co-evolving sites using the amino acid data generated by translating the nucleotide dataset (Kuru and Adebali, 2025) and the primate gene tree. Posterior probabilities for ancestral amino acid states were estimated with IQ-TREE3 [-asr option; (Wong et al., 2026, Yang et al., 1995)]. The position-specific amino acid tolerance scores were derived with PHACT (Kuru et al., 2022). The alignment was recoded into two binary datasets. In the first, the most frequent residue at each position, along with residues showing higher tolerance, was assigned to one state and all remaining residues to the other. The second binary dataset distinguished residues from gaps. Ancestral states were inferred independently for both alignments, and the probability of a state change along each branch was estimated for every position. For each pair of positions, a PHACE score was then calculated using the weighted concordance correlation coefficient between their branch-wise change profiles. Position pairs exceeding the default PHACE threshold were classified as co-evolving

### Cross-validation of *MC1R* sequence with *Trachypithecus shortridgei* reference genome

*Trachypithecus shortridgei* is a member of the golden-capped langur lineage, and was taxonomically split from capped langurs in 2001 (Cui et al., 2016, Groves, 2001b). To assess the invariability of the *MC1R* candidate sites in the capped langur complex and to provide further evidence that the candidate substitutions are fixed only in golden langurs, a reference genome for *Trachypithecus shortridgei* (NCBI Assembly: ASM5434569v1; GenBank: GCA_054345695.1) was queried. The *MC1R* coding sequence for *T. shortridgei* was retrieved by querying the reference genome assembly with the *T. geei MC1R* sequence using BLASTn.

### *In Silico* Structural Modelling of the MC1R Complex

Due to the lack of experimentally resolved structures for golden and capped langur MC1R, a human MC1R (PDB ID: 7F4D) structure was selected as a homologous template based on its high amino acid sequence identity (>90% for both target species). The three-dimensional structure of capped langur MC1R (considered to be wild type) was modelled via MODELLER (Šali and Blundell, 1993, Webb and Sali, 2016) alongside a machine-learning-based prediction with AlphaFold2 (Jumper et al., 2021) (Supplementary Figure S3). Subsequently, the golden langur MC1R structure (considered to be mutant) was derived by introducing the three amino acid substitutions directly into the validated capped langur model, followed by energy minimisation. Structures for unbound MC1R, the MC1R-G-protein complex, and the MC1R-α-MSH pairs for both species were obtained using this method. The structure for ASIP was predicted using AlphaFold2, and a docked MC1R-ASIP structure was predicted for both species using AlphaFold-multimer (Evans et al., 2021).

### Molecular Dynamics Simulation

A membrane composed of 70% POPC (1-palmitoyl-2-oleoyl-sn-glycero-3-phosphocholine) and 30% Cholesterol was used for all simulated MC1R systems (listed in Supplementary Table S2). To solvate the protein-membrane complex, a 20 Å layer of water was added to both the top and bottom of the simulation box, followed by system charge neutralisation using 150 mM NaCl. All MD simulations were executed within the GROMACS simulation engine (Berendsen et al., 1995, Van Der Spoel et al., 2005, Lindahl et al., 2020), with atomic parameters defined by the CHARMM36m force field (Huang et al., 2017). Energy minimisation was performed using the steepest-descent algorithm, while hydrogen-bond geometries were constrained with the LINCS algorithm (Hess et al., 1997). System relaxation was carried out in two distinct equilibration stages: first, a two-phase NVT ensemble maintained at 303.15 K using the Berendsen thermostat, followed by a four-phase NPT ensemble regulated at 1 atm with the Berendsen barostat. For each MC1R system, MD simulations were run for 800 ns under NPT conditions with a 2 fs integration time step. Temperature and pressure were controlled at 303.15 K and 1 atm using the Nosé-Hoover thermostat and Parrinello-Rahman barostat, respectively. Trajectory analyses were done using GROMACS built-in tools together with the MDAnalysis library (Michaud-Agrawal et al., 2011) and MDCIAO (Pérez-Hernández and Hildebrand, 2025), and 3D molecular representations were rendered using UCSF ChimeraX (Goddard et al., 2018).

## Results

### Candidate substitutions

Screening of the 18 candidate genes revealed a total of 18 nucleotide substitutions across eight genes between sequenced individuals of golden langur and capped langur (Supplementary Table S3). *In silico* functional prediction using ProtVar and SIFT identified *MC1R* as the most promising candidate. *MC1R* harboured three non-synonymous substitutions (**R**67**Q**, **T**137**A**, and **V**188**I**; Figure 1) and zero synonymous substitutions. CADD predicted that all three mutations were potentially deleterious. Among these, the **R**67**Q** substitution was also predicted by SIFT (evaluated across a high number of representative sequences) to impact protein function. Among the candidate mutations, **R**67**Q** and **T**137**A** have been previously linked to colour changes in literature (Nakayama et al., 2006, Rana et al., 1999, Savage et al., 2008, Sultana et al., 2017). Given these collective predictive and comparative insights, *MC1R* was selected as the primary candidate gene for detailed downstream evolutionary and functional analyses.

### MC1R conservation in primates

Gene-wide evolutionary rate profiling tests using unmarked phyloP runs with the *MC1R* primate gene tree (Figure 2) demonstrated that *MC1R* is a strongly conserved gene, with 659 and 657 out of the total 945 sites having positive GERP and LRT scores, respectively (Supplementary File S3). The evolutionary constraint is further supported by ConSurf results showing that most of the protein is strongly conserved (169 of 309 amino acids have ConSurf scores >5; Figure 3). Consistently, FUBAR reported that 128 of 309 codons in *MC1R* are under pervasive negative selection across primates, compared with only two under pervasive positive selection (Supplementary Table S4).

**Figure 2:**
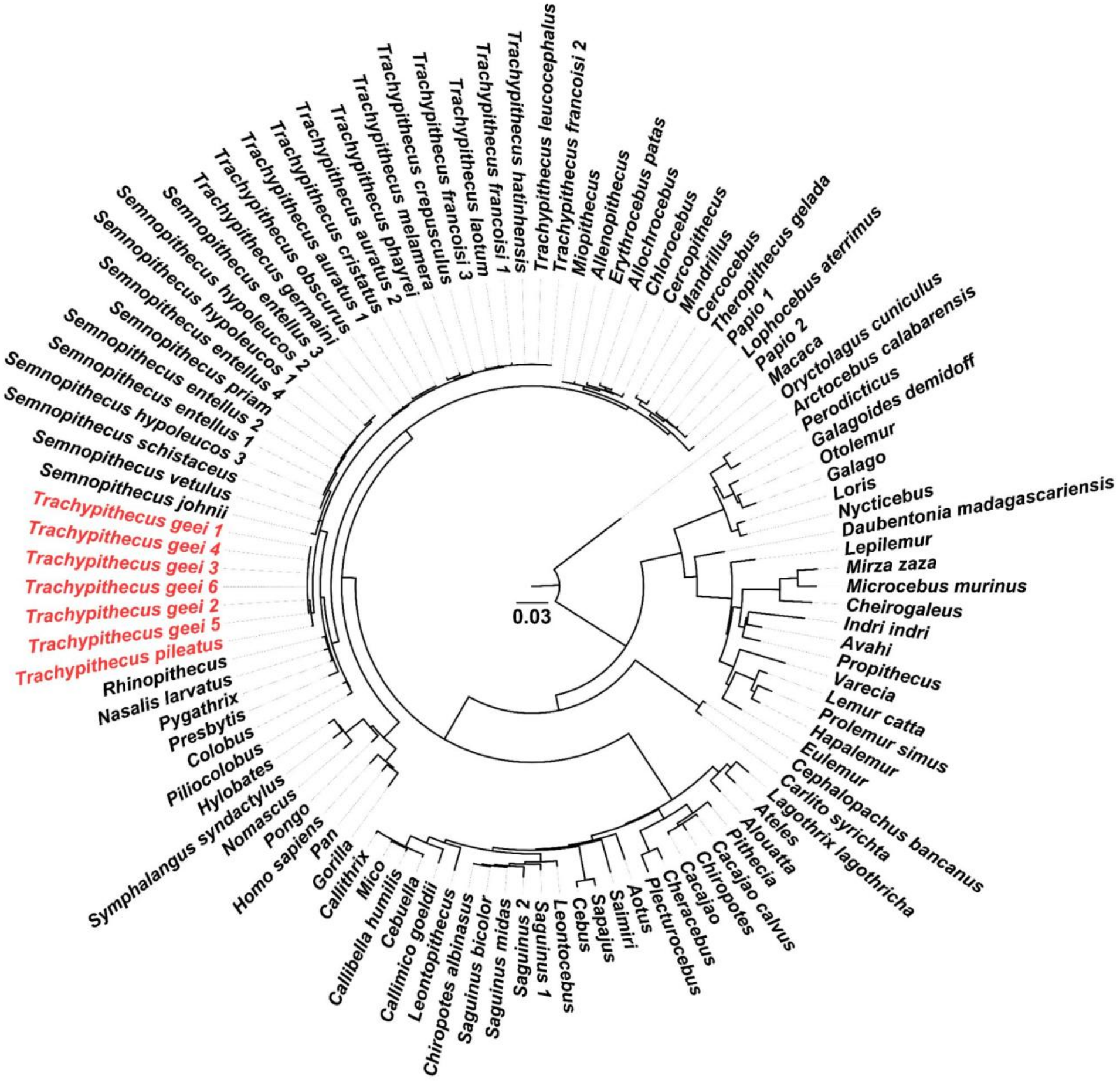
*MC1R* gene tree with the golden-capped langur lineage marked in the foreground. *Trachypithecus* and *Semnopithecus* have been expanded, while tips belonging to other genera have been collapsed. *Oryctolagus cuniculus* is the outgroup. The complete tree is available in Supplementary File S2.

**Figure 3:**
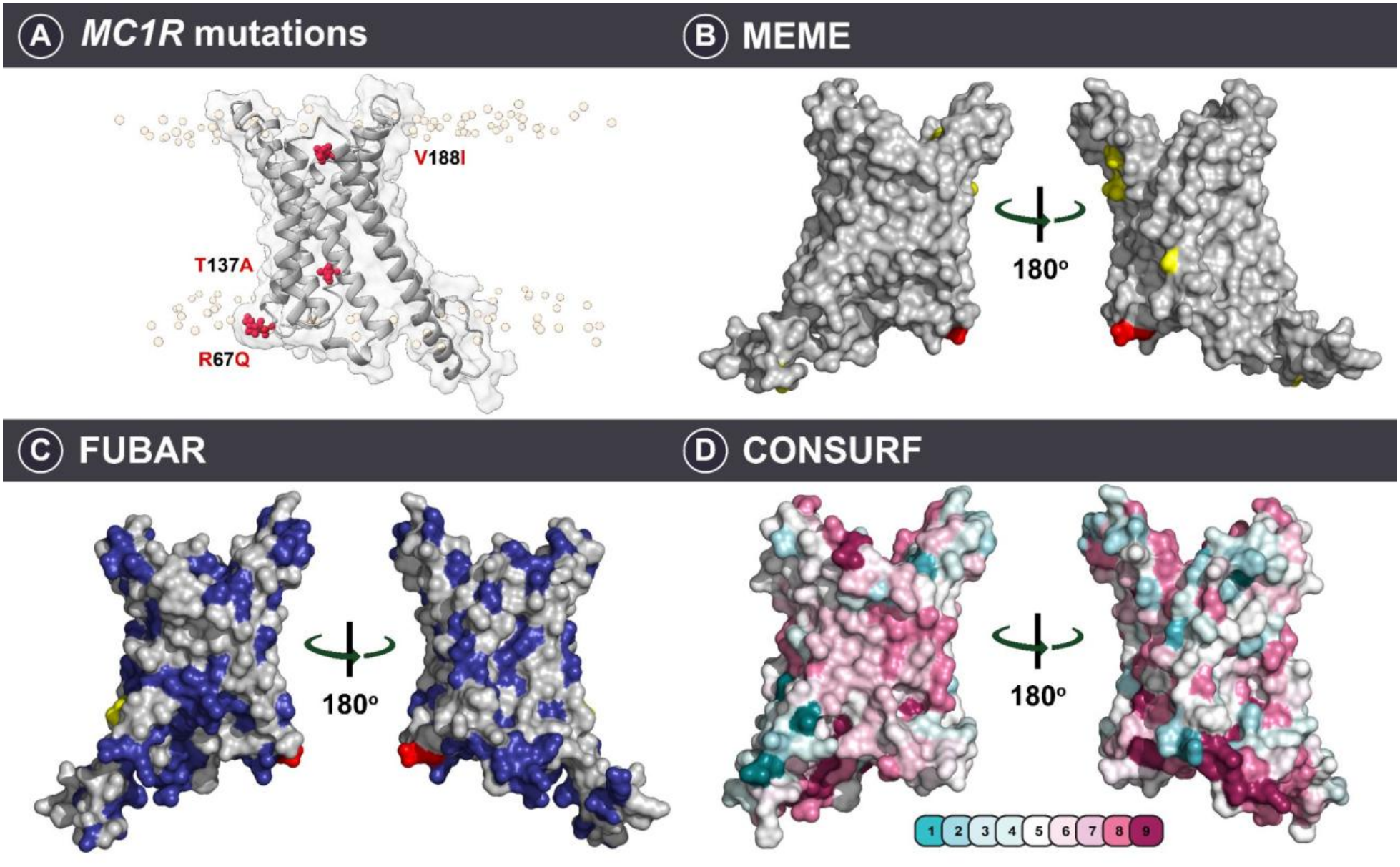
A) Structure of MC1R with sites 67, 137, and 188 marked in red; B) Episodically positively selected sites (MEME unmarked run) mapped onto the golden langur-predicted MC1R structure (marked in yellow). Site 67, also under episodic positive selection, is marked in red; C) Sites under pervasive selection (FUBAR), mapped onto the golden langur-predicted MC1R structure (yellow for pervasively positively selected sites, blue for pervasively negatively selected sites, and red for site 67, also under pervasive negative selection); D) ConSurf scores for all residues mapped onto the golden langur-predicted MC1R structure. The scores correspond to the colours mentioned in the scale below.

### Evolutionary constraints across the candidate sites in *MC1R*

Evaluating evolutionary constraints across the three candidate sites in *MC1R* revealed a clear contrast between broad gene-wide conservation and lineage-specific selection (Table 1). Across the unmarked tree, gene-wide phyloP metrics showed nucleotide-specific variation in evolutionary rates, with nucleotide position 200 (codon 67) showing weak conservation signals. Nucleotide 409 (codon 137) was fast-evolving (negative scores), and nucleotide 562 (codon 188) was consistently conserved across the alignment. Baseline amino acid conservation scores from ConSurf were moderate, with **R**67**Q** being mildly conserved. Consistent with amino acid conservation patterns, FUBAR showed that codon 67 was pervasively negatively selected. There was no statistical support for pervasive selection at codons 137 and 188.

**Table 1:** Evolutionary conservation and selection analysis of candidate substitutions in MC1R between capped and golden langurs.

| **Mutations** |  |  |  |  |
|---|---|---|---|---|
| Nucleotide changes in golden langur (*T. geei*) |  | **G**200**A** | **A**409**G** | **G**562**A** |
| Amino acid changes in golden langur (*T. geei*) |  | **R**67**Q** | **T**137**A** | **V**188**I** |
| Location of mutation in MC1R structure |  | Intracellular region (ICL1) | TM region (TM3) | Towards extracellular region (TM5) |
| Putative effect of mutation on MC1R function |  | Interaction with Gα and Gβ | TM signaling | Interaction with α-MSH or ASIP |
| **Selection Test** | **Tests For** | **Scores** |  |  |
| **phyloP** |  |  |  |  |
| GERP<br>(Unmarked tree only) | Nucleotide Conservation/Acceleration | 0.343 | -2.125 | 1.471 |
| LRT<br>(Unmarked tree) | Nucleotide Conservation/Acceleration | 0.077 | -0.543 | 0.49 |
| LRT<br>(Golden-Capped subtree) | Nucleotide Conservation/Acceleration in Subtree | -2.813 | -2.824 | -3.5 |
| **Consurf** |  |  |  |  |
| Consurf Score | Amino Acid Conservation | 6 | 5 | 4 |
| **PAML** |  |  |  |  |
| Branch-site model | Lineage and site-specific Positive Selection | 0.883 | 0.879 | 0.876 |
| **HyPhy** |  |  |  |  |
| FUBAR<br>Prob[α>β] | Pervasive Negative Selection | 0.9 | 0.28 | 0.244 |
| MEME<br>(Unmarked Tree) | Episodic Positive Selection | p = 0.05 (LRT = 2.03) | p = 0.25 (LRT = 1.01) | p = 0.33 (LRT = 1.14) |
| MEME Marked<br>(Golden-Capped Subtree) | Episodic Positive Selection in specified Subtree | p = 0.01 (LRT = 5.35) | p = 0.01 (LRT = 8.83) | p = 0.01 (LRT = 9.03) |
| **TreeSAAP** |  |  |  |  |
| TreeSAAP<br>Radical Property<br>(Golden langur vs Capped langur) | Change in Amino Acid Physiochemical Properties | *pH* |  | *pK'* |
| TreeSAAP Significance | Change in Amino Acid Physiochemical Properties | Z=1.961 (p < 0.05) |  | Z=1.667 (p < 0.05) |
| TreeSAAP Magnitude | Change in Amino Acid Physiochemical Properties | 7 |  | 8 |

In contrast to these broad dataset patterns, targeting the golden-capped langur subtree revealed the candidate nucleotides as rapidly evolving in the foreground lineage. When calculated specifically for this marked subtree, phyloP scores for all three nucleotides dropped sharply into highly negative values. PAML branch-site models further supported lineage-specific positive selection along the clade, assigning moderate-to-high posterior probabilities to all three candidate codon sites (Supplementary Table S5). Crucially, while unmarked-tree MEME tests detected only marginal episodic selection for **R**67**Q** (p=0.05) and non-significant signals for **T**137**A** and **V**188**I**, restricting MEME to the marked golden-capped subtree confirmed statistically significant episodic positive selection across all three candidate sites (p=0.01). The detailed results for all these tests are presented in Table 1.

Summary of evolutionary scores across three nucleotide sites containing candidate substitutions (**G**200**A**, **A**409**G**, and **G**562**A**) and their corresponding amino acid changes (**R**67**Q**, **T**137**A**, and **V**188**I**). Conservation levels and selection dynamics were evaluated using phyloP (GERP and LRT), ConSurf, FUBAR, MEME, and TreeSAAP across the whole primate *MC1R* tree. Targeted conservation (phyloP LRT) and selection dynamics (PAML branch-site models and MEME) were also evaluated by specifying the golden-capped langur clade as the foreground subtree.

### Physiochemical impact of Amino Acid Substitutions

TreeSAAP analyses demonstrated that two of the three candidate substitutions induce statistically significant, radical shifts in amino acid physiochemical properties between golden langur and capped langur (Table 1). The **R**67**Q** substitution drives a radical alteration in isoelectric point (*pH*), while the **V**188**I** substitution results in a radical shift in the Equilibrium constant (ionisation of COOH) (*pK’*). According to (McClellan and Ellison, 2010), TreeSAAP’s evaluation of both properties exhibits high predictive accuracy (>85%) for identifying true functional radical changes.

Conversely, the **T**137**A** substitution did not exhibit statistically significant radical property shifts in this pairwise comparison (a complete summary of all evaluated physiochemical properties is provided in Supplementary Table S6).

### Co-evolution among the candidate sites

To evaluate whether potential compensatory changes have occurred within *MC1R*, we assessed intramolecular co-evolution at the three candidate sites using BGM and PHACE correlation analyses (Supplementary Table S7). BGM predicted sites 137 and 188 to be co-evolving with sites 15 and 25, respectively (posterior probability >0.5). However, these site pairs had very low PHACE correlation scores (<0.3). Site 67 did not show any significant co-evolution with any other site in the BGM framework, nor did it display elevated PHACE correlation scores with any other site. Furthermore, there was no evidence of co-evolution among the three candidate sites from these two tests.

### Invariability of *MC1R* sites in the Capped Langur lineage

Sequence alignment confirmed that *T. shortridgei MC1R* is identical to capped langur *MC1R* across all three candidate positions (retaining ancestral **R**67 and **V**188, while harbouring derived 137**T**) (Figure 1). The only difference lies at site 168 (**V**168**I** for *T. shortridgei*). This further supports that **R**67**Q** and **V**188**I** remain strictly fixed and unique to golden langurs.

### Local Structural Alterations Induced in Golden Langur MC1R

When superimposing the two predicted MC1R structures, the capped langur MC1R was observed to have its TM6 bend outward from the core compared to the golden langur (Supplementary Figure S2). MDCIAO results show that **R**67**Q** (located on the ICL1 in the intracellular region) substantially alters the local contact dynamics and total interaction density of MC1R. Due to its long, positively charged side chain, **R**67 forms stronger, more persistent interactions overall, resulting in a higher cumulative contact frequency than **Q**67. **R**67 engages strongly with membrane phospholipid headgroups (notably POPC360 and POPC371) primarily through side-chain contacts, and also participates in sterol binding with CHL1296. Conversely, the neutral, polar side chain of **Q**67 reduces total lipid contact occupancy and has no cholesterol interaction. The polar, hydroxyl-bearing **T**137 residue (located in TM3) in capped langur MC1R maintains a highly persistent, side-chain-driven interaction with phospholipids (POPC347). In contrast, the smaller, nonpolar **A**137 residue interacts almost exclusively with cholesterol (CHL1278). With respect to **V**188**I** (located towards the extracellular region of TM5), the interactions with neighbouring MC1R residues remain relatively unchanged due to the similar chemical nature of valine and isoleucine. However, **V**188 in capped langur engages strongly with cholesterol, whereas **I**188 in golden langur shows no cholesterol around its neighbour (Table 2).

**Table 2:** Comparison of local neighbourhood interaction dynamics (MDCIAO) for mutated MC1R residues between capped and golden langur.

| **Position** | **Species (Variant)** | **Cumulative Frequency (Residue pairs)** | **Key interaction partners in membrane & frequencies** |
|---|---|---|---|
| **Residue 67** | Capped langur (**R**67) | 2.1 | POPC360 (0.81), POPC371 (0.65), CHL1296 (0.11) |
|  | Golden langur (**Q**67) | 1.38 | Reduced lipid occupancy; 0.00 cholesterol interaction |
| **Residue 137** | Capped langur (**T**137) | 2.81 | POPC347 (0.99, persistent phospholipid) |
|  | Golden langur (**A**137) | 3.05 | CHL1278 (0.81, exclusive cholesterol) |
| **Residue 188** | Capped langur (**V**188) | 4.04 | Strong cholesterol engagement; standard MC1R<br>neighbor contacts |
|  | Golden langur (**I**188) | 3.49 | No cholesterol engagement; standard MC1R neighbor contacts |

### Differential interaction of MC1R with Gα and Gβ

To evaluate the overall structural stability of the MC1R-G-Protein complex, the minimum distance between MC1R and Gα and Gβ was continuously monitored throughout the MD simulation. The MC1R-Gα distance remained consistently stable in both the capped langur and golden langur systems, along with the short-range residue interaction energy across the binding interface (Figure 4). To determine whether specific local interaction patterns varied despite these macro-level similarities, detailed analyses of contact frequency, hydrogen bonding, and salt bridges were carried out at the interfacial residues (Table 3). The MC1R-Gα interface in capped langur exhibits a higher total number of predicted interacting residue pairs than in golden langur. Capped langur MC1R was predicted to form a higher number of hydrogen bonds with Gα than golden langur MC1R, but the cumulative hydrogen-bond lifetime is higher in golden langur than in capped langur. The number of electrostatic salt-bridge interactions and their cumulative lifetimes are drastically reduced in golden langur MC1R as opposed to capped langurs. In conjunction, these metrics indicate that the MC1R-Gα interface is slightly stronger in capped langurs rather than in golden langurs.

**Figure 4:**
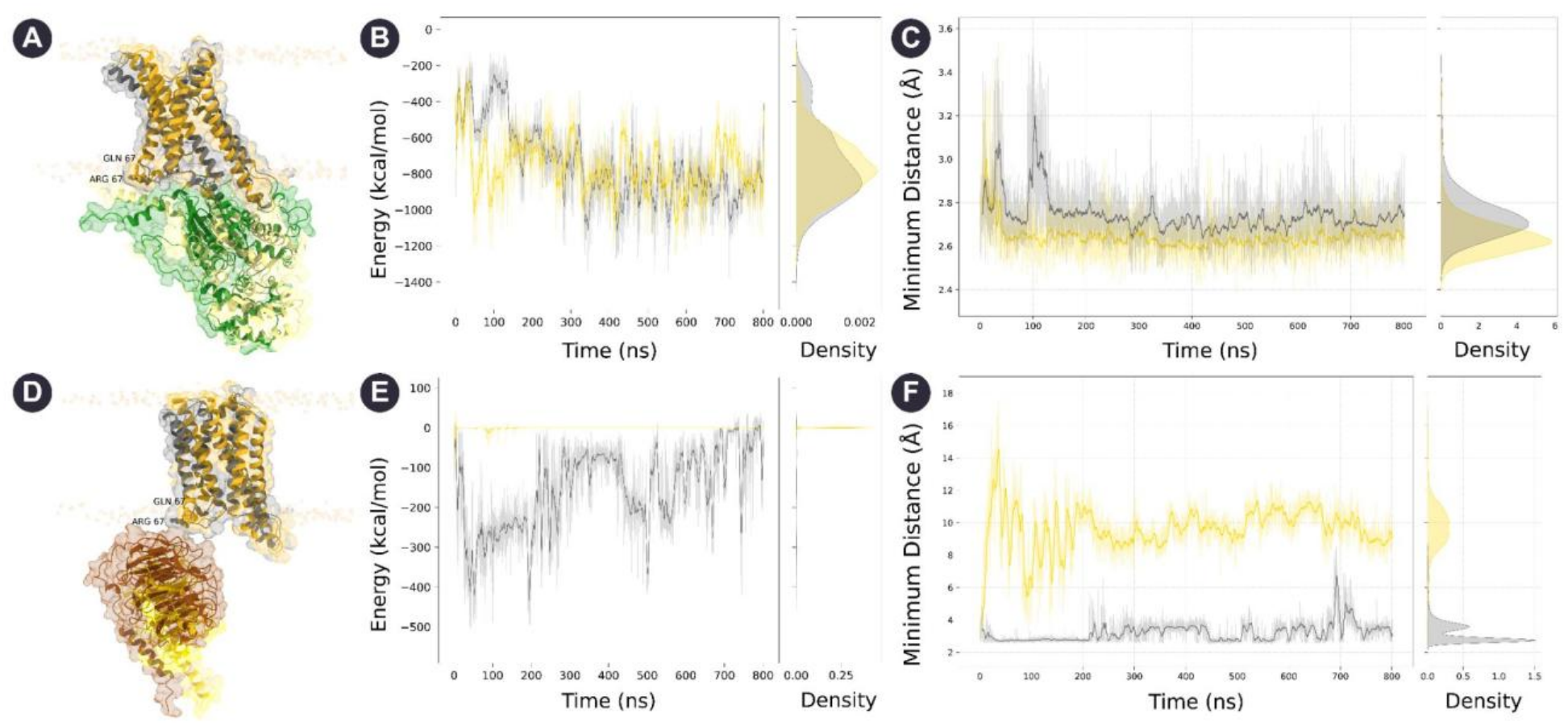
A) Complete MC1R docked structure with Gɑ (GβƔ made transparent). Golden langur and capped langur docked structures are superimposed, with grey and dark green representing capped langur MC1R and Gɑ, respectively, whereas golden and light green represent golden langur MC1R and Gɑ, respectively. B) Energetics plot for the MC1R-Gɑ interaction. C) MC1R v/s Gɑ minimum distance plot. D) Complete MC1R docked structure with GβƔ (Gɑ made transparent). Golden langur and capped langur docked structures are superimposed, with grey and dark brown representing capped langur MC1R and GβƔ, respectively, whereas golden and light yellow represent golden langur MC1R and GβƔ, respectively. E) Energetics plot for the MC1R-Gβ interaction. F) MC1R v/s Gβ minimum distance plot. For all plots, grey represents capped langur, and yellow represents golden langur.

**Table 3:** Comparative table of interactions between MC1R and its co-regulators for capped langurs and golden langurs.

| **Interface Metric / Feature** | **Capped Langur MC1R** | **Golden Langur MC1R** |
|---|---|---|
| **MC1R-Gα interaction** |  |  |
| **Persistent Interface Contact (≥ 45% Frequency Cutoff)** |  |  |
| Total Persistent Contact Pairs | 29 pairs | 25 pairs |
| Pure Hydrophobic (Nonpolar-Nonpolar) | 3 pairs (10.3%) | 2 pairs (8.0%) |
| Nonpolar-Mixed Pairs (Polar/Charged) | 11 pairs (37.9%) | 12 pairs (48.0%) |
| Pure Hydrophilic (Polar-Polar/Charged) | 15 pairs (51.7%) | 11 pairs (44.0%) |
| **Hydrogen Bonds (> 10% Frequency Cutoff)** |  |  |
| Total H-Bond Pairs | 9 interaction pairs | 8 interaction pairs |
| Cumulative H-Bond Lifetime | 146.79% (11,767 total frames) | 217.83% (17,468 total frames) |
| Max lifetime interaction pair | 22.55% (**R**227:NH2 – **T**319:O) | 43.78% (**K**226:NZ – **D**343:OD2) |
| Primary MC1R residues | **R**227 (87.20%), **R**151 (34.77%), **H**225 (13.39%), **L**69 (11.43%) | **K**226 (96.58%), **T**308 (83.25%), **E**304 (38.00%) |
| Primary Gα residues | **D**343, **T**319, **D**215, **R**38 | **D**343, **K**28, **T**350, **K**25, **Y**391 |
| **Salt Bridges (≥ 50% Frequency Cutoff)** |  |  |
| Total Salt Bridge Pairs | 10 distinct interaction pairs | 2 interaction pairs |
| Primary MC1R residues | **R**227, **R**151, **E**304 | **K**226 |
| Primary Gα residues | **D**343, **D**215, **R**38 | **D**343 |
| Highest Single Pair Lifetime | 51.41% (**R**227:NH2 – **D**343:OD2) | 82.09% (**K**226:NZ – **D**343:OD2) |
| Cumulative salt bridge Lifetime | 331.43% | 158.50% |
| **MC1R-Gβ interaction** |  |  |
| **Persistent Interface Contacts (≥ 50% Frequency Cutoff)** |  |  |
| Total Persistent Contacts Pairs | 3 pairs | Nil |
| **R**271(MC1R) – **D**312(Gβ) | 69.51% (5,572 frames) | Nil |
| **R**271(MC1R) – **F**335(Gβ) | 51.88% (4,159 frames) | Nil |
| **R**271(MC1R) – **D**333(Gβ) | 51.28% (4,111 frames) | Nil |
| Cumulative Interfacial Occupancy | 172.67% | Nil |
| **MC1R-α-MSH interaction** |  |  |
| **Overall Interface Metric / Feature** |  |  |
| Total Contact Pairs | 41 pairs | 35 pairs |
| Cumulative Frequency | 3083.56% | 2838.39% |
| **Hydrogen Bonds (> 50% Frequency)** |  |  |
| Total H-bond Pairs | 2 pairs | 1 pairs |
| **R**8:NE (α-MSH) – **D**85:OD2 (MC1R) | 81.06% | 70.40% |
| **F**7:N (α-MSH) – **E**58:OE1 (MC1R) | 52.29% | – |
| Cumulative H-Bond Frequency | 133.35% | 70.40% |
| **Salt Bridges (> 50% Frequency)** |  |  |
| Total Salt-bridge Pairs | 1 pairs | 1 pairs |
| **D**85:OD2 (MC1R) – **R**8:NH2 (α-MSH) | 96.96% | 83.83% |
| Cumulative Salt Bridge Lifetime | 96.96% | 83.83% |
| **MC1R-ASIP interaction** |  |  |
| **Overall Interface Metric / Feature (> 50% Frequency)** |  |  |
| Pairs > 50% Frequency | 28 pairs | 35 pairs |
| Cumulative Frequency (> 50%) | 2094.60% | 2732.41% |
| **Hydrogen Bonds (> 50% Frequency)** |  |  |
| Pairs > 50% Lifetime | 0 pairs | 3 pairs |
| Cumulative Frequency (> 50%) | 0.00% | 179.42% |
| **Salt Bridges (> 50% Frequency)** |  |  |
| Pairs > 50% Lifetime | 9 pairs | 6 pairs |
| Cumulative Frequency (> 50%) | 577.91% | 536.25% |

Unlike Gα, a pronounced disparity in the MC1R-Gβ minimum distance was observed (Figure 4) (from ∼4 Å in capped langur to ∼10 Å in golden langur), along with a similar trend for their interfacial residue interaction energies. Contact frequency analysis revealed no MC1R contacts with Gβ in golden langurs (Table 3). This suggests that the **R**67**Q** mutation may disrupt the MC1R–Gβ interaction network.

### Differential interaction of MC1R with α-MSH and ASIP

Upon comparing the minimum distances of the MC1R-α-MSH and MC1R-ASIP pairs, no significant difference between the capped langur and golden langur systems was found (Figure 5). Fine-scale differences were observed in the contact frequency, hydrogen bonds, and salt bridges in the interface region of MC1R–α-MSH and MC1R-ASIP (Table 3). In the MC1R-α-MSH interface, the capped langur MC1R complex showed a higher total number of residue contact pairs with cumulative contact lifetime than the golden langur complex. The number and cumulative lifetimes of hydrogen bonds and salt bridges at the MC1R-α-MSH interface also followed this trend. Meanwhile, the total contact pairs and the cumulative contact frequencies at the MC1R-ASIP interface were higher for the golden langur complex than the capped langur complex. Three predicted hydrogen bond pairs were observed in the golden langur complex, as opposed to none in capped langurs. The capped langur complex showed a higher number of salt bridges than the golden langur complex, but their cumulative lifetimes were similar for both. These results imply that α-MSH binds slightly more strongly to MC1R in the capped langur complex relative to the golden langur complex, with the exact reverse for ASIP.

**Figure 5:**
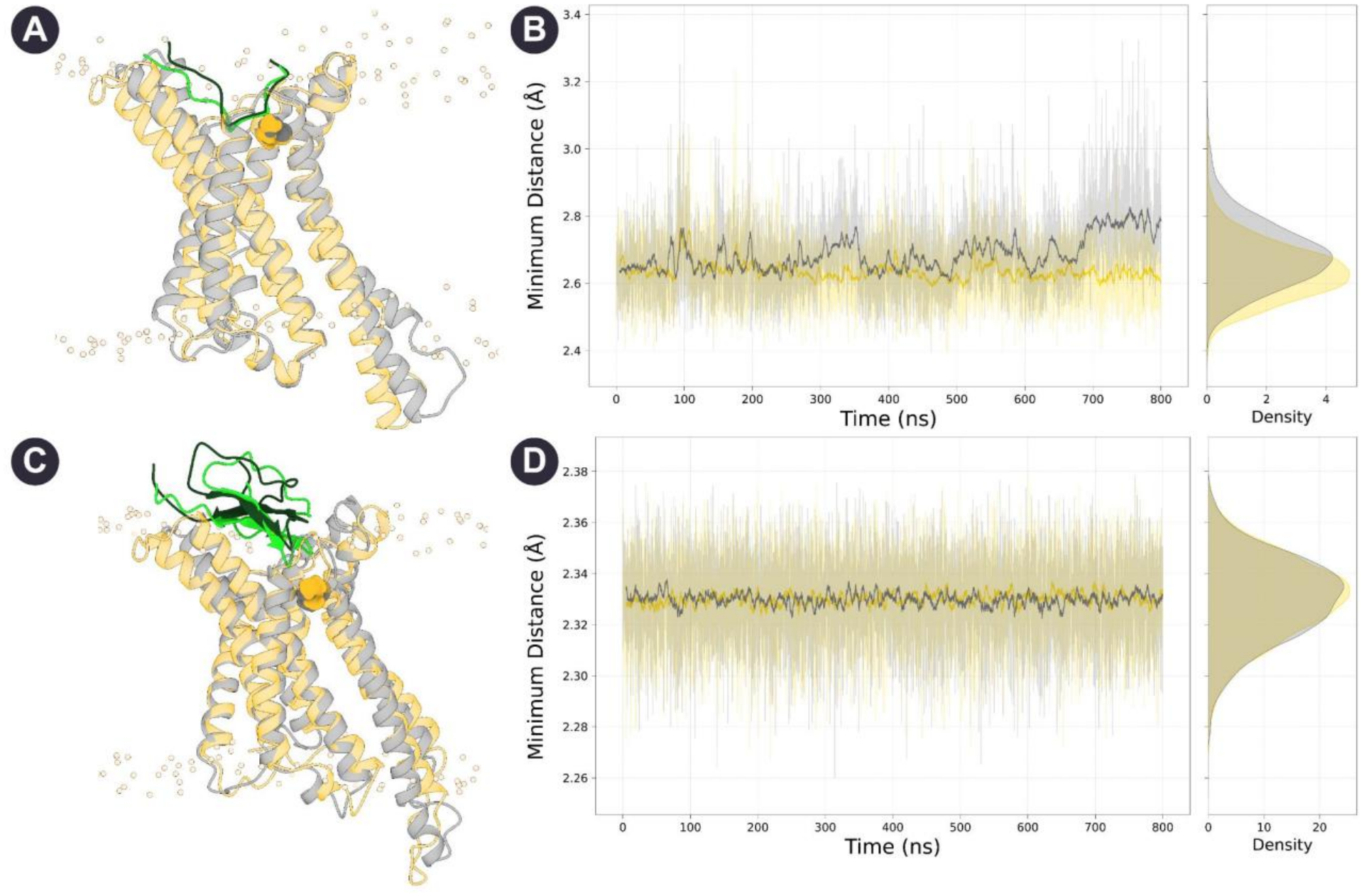
A) Superimposed structure of MC1R docked to ɑ-MSH. Grey and dark green represent capped langur MC1R and ɑ-MSH, respectively, whereas golden and light green represent golden langur MC1R and ɑ-MSH, respectively. B) MC1R v/s ɑ-MSH minimum distance plot. C) Superimposed structure of MC1R docked to ASIP. Grey and dark green represent capped langur MC1R and ASIP, respectively, whereas golden and light green represent golden langur MC1R and ASIP, respectively. D) MC1R v/s ASIP minimum distance plot. For both plots, grey represents capped langur and yellow represents golden langur.

## Discussion

Given that coat colour is a polygenic trait, a systematic evaluation of fixed non-synonymous substitutions across 18 candidate genes in golden langurs relative to capped langurs was carried out. Since the colour difference between golden and capped langurs is consistent, candidate variants that were not fixed across all six golden langur genomes were filtered out as unlikely drivers of major colour shifts. Among all candidate genes, *MC1R* emerged with the most compelling evidence for causing colour change, harbouring three notable non-synonymous substitutions and zero synonymous substitutions. *MC1R* is a heavily conserved gene under pervasive negative selection in primates, thus demonstrating strong functional constraints.

Among the three candidate substitutions in *MC1R*, codon 67 (nucleotide position **G**200**A**) was mildly conserved according to ConSurf and pervasively negatively selected according to FUBAR, potentially indicating functional constraint. In humans, **R**67**Q** is a low-frequency variant (Nakayama et al., 2006, Rana et al., 1999, Savage et al., 2008) associated with reduced intracellular cAMP production and diminished downstream signalling, though experimental results remained non-significant (Nakayama et al., 2006). Visualisation of the MC1R cryo-EM structure (PDB: 7F4D) placed residue 67 directly at the interaction interface between the first intracellular loop (ICL1) and the Gβ (Figure 4). A significant, radical shift in isoelectric point, as predicted by TreeSAAP, could affect the electrostatic interactions between MC1R and Gβ. This was further validated by our MD simulation results, which showed a significant increase in the MC1R-Gβ minimum distance along with interfacial residue interaction energies (Figure 4). Furthermore, this substitution appears to result in reduced phospholipid occupancy and zero cholesterol interaction (Table 2). Zero interactions were seen between MC1R and Gβ in golden langurs, likely due to the **R**67**Q** mutation. This significant reduction in Gβ binding could also decrease the overall stability of the MC1R-G protein complex. While there was no significant change in MC1R-Gα minimum distance or interfacial residue interaction energies, a small decrease in the number of bonds between the two was observed. This lack of observed change could be due to a low simulation time (800 ns) limited by computational constraints; if simulated for longer (10-30 µs), we could expect a consequential change in MC1R-Gα binding as well.

Interestingly, **R**67**Q** is absent in all other primate species except for *Hylobates abbotti*. *H. abbotti* is sexually monomorphic in colour and displays grey-to-brown coloured fur, with infants being lighter coloured or golden (iNaturalist, 2026, Mootnick, 2006, New England Primate Conservancy, 2024). Other grey gibbons are known to be much darker, while several members of the Hylobatidae clade are known to have sexually dimorphic colours (CP, 1972, Groves, 2001b, Mittermeier and Wilson, 2013, Mootnick, 2006). The **R**67**Q** mutation present in *H. abbotti* could explain its comparatively browner phenotype, but adults of this species do not display the creamy golden colour seen in golden langurs. This could be explained by the complete absence of ASIP in the clade (Nakayama and Ishida, 2006). The effects of these changes, along with those in other candidate genes, need to be thoroughly investigated to determine the cause of these phenotypes.

Codons 137 and 188 are not pervasively negatively selected according to FUBAR, and have near-neutral ConSurf scores, indicating relaxed functional constraints in these regions for primates. Codon 137 (nucleotide position **G**409**A**, located in TM3) was previously shown to be associated with lighter pelage/feather colouration in ducks when the amino acid is substituted to T (Sultana et al., 2017). Notably, capped langur carries the derived 137**T** allele, whereas golden langur retains the ancestral 137A state conserved across other *Trachypithecus* species (Figure 1). No significant radical physiochemical property changes at this position were flagged by TreeSAAP, and minor changes in lipid/cholesterol binding were observed after MD simulations. Overall, the functional impact of this mutation remains unknown. The functional and phenotypic consequences of **V**188**I** (nucleotide **G**562**A**) remain largely uncharacterised in primates. Located in the extracellular region (TM5), **V**188**I** could influence MC1R interactions with α-MSH or ASIP. TreeSAAP predicts the mutation to introduce a significant physicochemical shift in the equilibrium constant for carboxyl group ionisation, and MD simulations predict a marked decrease in cholesterol engagement at the site. Minimum distances for MC1R-α-MSH and MC1R-ASIP remained largely unaffected, but fine-scale improvement in MC1R-ASIP and reduction in MC1R-α-MSH in golden langurs indicate a potential shift in binding preferences for MC1R towards ASIP instead of α-MSH, which could potentially impact phenotype.

The candidate substitutions in *MC1R* appear to alter the organism’s fur colour by shifting the phaeomelanin-to-eumelanin ratio. **R**67**Q** at the binding site appears to prevent MC1R-Gβ binding, which may destabilise the overall MC1R-G Protein complex enough to reduce cAMP signalling, but not sufficiently to completely halt eumelanin production, as demonstrated by (Nakayama et al., 2006). Furthermore, V188I potentially shifts MC1R binding preference from α-MSH to ASIP. This could further increase the phaeomelanin-to-eumelanin ratio, resulting in a phenotype that retains black coloured skin that is also seen in capped langurs, but loses all dorsoventral countershading in its coat, making it completely golden.

Unlike many other *Trachypithecus* members, capped langurs possess strong dorsoventral countershading (Groves et al., 2013, Harding, 2010), possibly due to the differential *ASIP* expression across the body (Hoekstra, 2006, Manceau et al., 2011, Vrieling et al., 1994). This change might be further driven by a derived **T**95**R** missense mutation that is shared by the golden-capped langur lineage and is absent from other *Trachypithecus* species (Figure 1). At the same residue, a different substitution (**T**95**M**) is a documented partial loss-of-function variant (Elfakir et al., 2010, Fernandez et al., 2007) also reported in three *Alouatta* species (Mundy and Kelly, 2003). Similarly, **T**95**R** likely could act as a partial loss-of-function mutation that shifts pigment synthesis toward phaeomelanin in capped langurs. The golden-capped langur lineage also consists of *T. shortridgei*, which was split from capped langurs in 2001 (Cui et al., 2016, Groves, 2001b). This split was based on morphological characters including its silvery-grey and black coat colour (Groves, 2001b, Mittermeier and Wilson, 2013). The capped langur *MC1R* sequence was nearly identical to that of *T. shortridgei*, indicating that the *MC1R* allele observed in capped langur could be fixed across the broader capped langur species complex, except at site 168. Consequently, the derived non-synonymous substitutions identified in golden langurs represent lineage-specific fixations that arose after divergence from the common ancestor. However, given the near-identical *MC1R* sequence, the colour difference of *T. shortridgei* with other members of the golden-capped langur lineage could be driven by other factors.

Across primates, *MC1R* is governed by pervasive negative selection and high sequence conservation, reflecting severe functional constraints that restrict deviations from the ancestral state and purge non-synonymous mutations that disrupt receptor integrity. However, the episodic positive selection observed in the golden-capped langur clade at codons 67, 137, and 188 suggests that the ancestral population experienced a temporary burst of positive selection due to transient selective pressures, resulting in a change in the *MC1R* sequence. A compelling driver for this transition is the biogeographic separation of the ancestral population, likely initiated by its division by the Manas River barrier. A founding population of golden langurs was potentially isolated by the Manas River, resulting in a severe population bottleneck, as evidenced by dips in effective population size in golden langur PSMC graphs (Kuderna et al., 2023, Qi et al., 2026). A likely explanation is that the *MC1R* variants were part of the founding population, and these substitutions became fixed in the golden langur population via genetic drift. However, since non-synonymous substitutions are expected to be purged in genes under negative selection to maintain gene function, the species-level fixation of mutations that cause a functional change in such a gene, especially at a site under pervasive negative selection (site 67), would be more likely under selective pressures. An example where one species shows no directional fixation of colour morphs is *Trachypithecus auratus*, which has a dark (melanic) and a rarer orange (erythristic) morph (Mundy and Kelly, 2003). Unlike in *T. auratus*, where coat colour remains polymorphic and unlinked to *MC1R* (Mundy and Kelly, 2003), golden langurs show a clear direction towards a single coat colour phenotype driven by functionally relevant *MC1R* mutations.

Furthermore, these three sites are not co-evolving with each other within *MC1R* or at any other residue, suggesting that they are not functionally compensating for each other and that they have an evolutionary direction. Thus, following geographic isolation, the golden langur population may have experienced transient selective pressures that may be absent today. Reports of hybridisation between golden and capped langurs (Choudhury, 2008, Wangchuk, 2005) suggest that coat-colour-based sexual selection may be absent in these species, further supporting the idea that the transient selective pressures may not exist today. These selective pressures, along with the demographic bottleneck, could have possibly established the molecular foundation for coat colour differentiation between these sister species.

### Limitations and Future Directions

The current study utilises six golden langur and one capped langur genomes to determine the molecular mechanism underlying the difference in coat colour between the two species, but is limited by the low number of genomes. Future studies can focus on assessing the frequency and geographic distribution of the candidate *MC1R* mutations in the golden and capped langur populations. Furthermore, the effects of candidate *MC1R* mutations on cAMP signalling can be confirmed using in vitro functional assays.

## Conclusion

Our findings demonstrate that the **R**67**Q**, **T**137**A**, and **V**188**I** non-synonymous substitutions in the highly conserved *MC1R* gene represent compelling candidates driving the coat colour divergence between golden langurs and capped langurs. Structural visualisation and MD simulations indicate that **R**67**Q** destabilises the binding interface between MC1R and downstream G-protein subunit β, potentially dampening intracellular cAMP signalling. These substitutions also seem to alter the binding preference of golden langur MC1R from α-MSH to ASIP, further affecting signalling. This alteration in signalling is proposed to increase the phaeomelanin-to-eumelanin ratio, promoting phaeomelanin synthesis without fully abolishing eumelanin production—a mechanism consistent with the characteristic golden fur and dark skin phenotype of golden langurs. Moreover, these sites appear to undergo episodic positive selection within the golden–capped langur lineage. Cumulatively, these lineage-specific functional changes provide a molecular mechanism for coat colour differentiation, a defining trait between these two sister species.

## Acknowledgements

The authors extend their gratitude to Kaushik Sarkar for providing a photograph of a capped langur (Figure 1B) for which he owns the rights. The authors would also like to thank Prof. Uma Ramakrishnan for providing valuable suggestions, and Madhura Agashe for providing insightful comments on the manuscript.

## Conflict of Interest

The authors declare no conflict of interest.

## Notes

### Competing Interest Statement

The authors have declared no competing interest.

