## Supplementary Material for "The Midas phenotype: Uncovering the genomic underpinnings of the coat colour difference in two closely-related primates"

**Supplementary Figures**

**Supplementary Figure S1:** A STRING network depicting some of the functional proteins associated with MC1R in humans. ASIP, TYRP1, TYR, OCA2, SLC45A2, SLC25A5, POMC, GNAS, and GNB1 were all selected as candidate genes for comparison between golden and capped langurs.

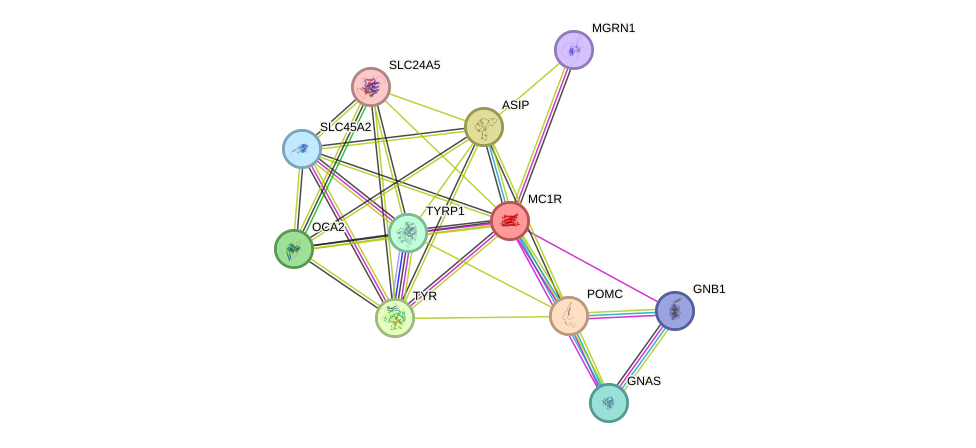

**Supplementary Figure S2:** Superimposed MC1R structures for capped langur (gray) and golden langur (yellow)

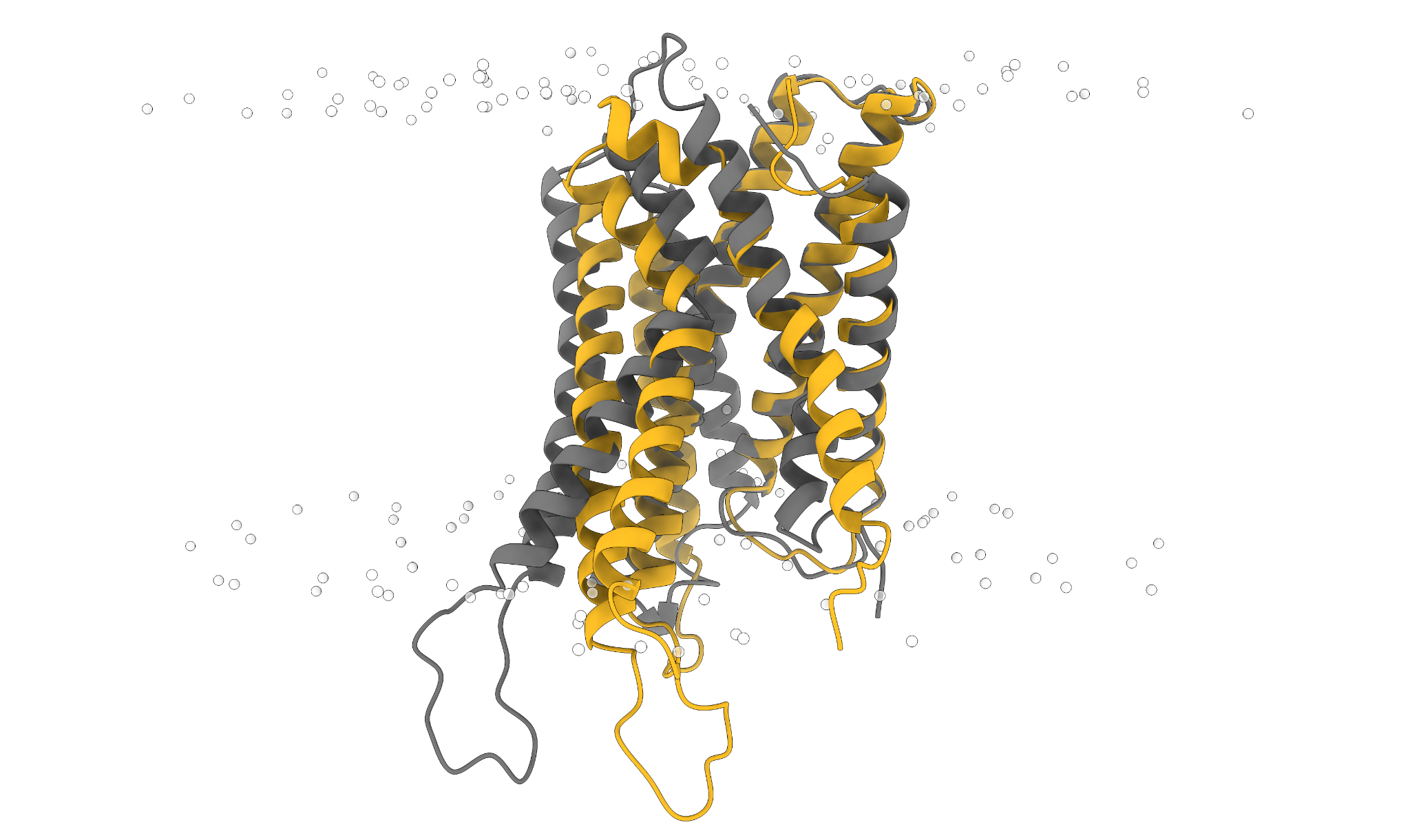

**Supplementary Figure S3:** (A) Human MC1R complex (7F4D) was used to model the full construct capped langur MC1R structure (B).

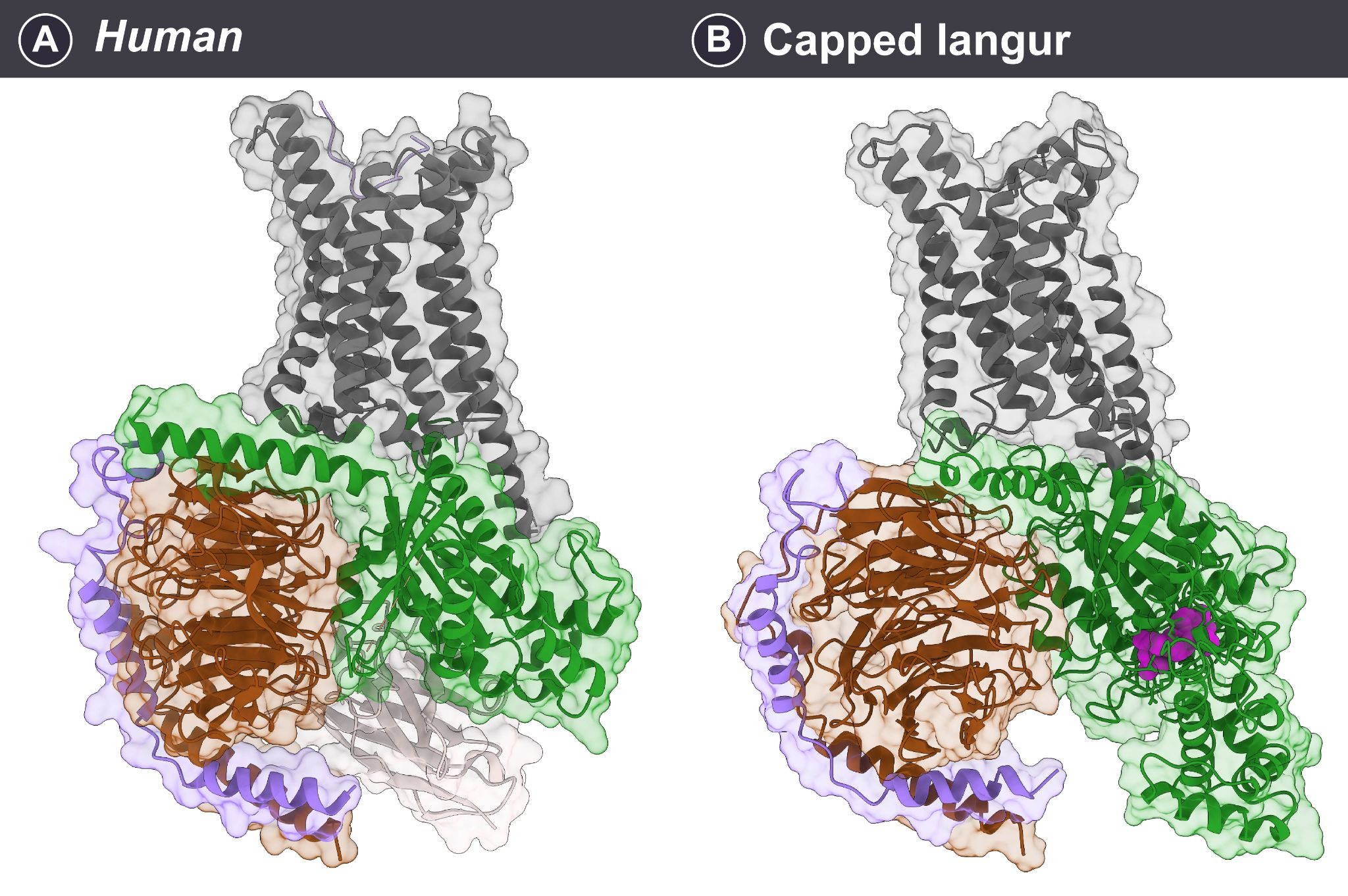

**Supplementary Tables**

**Supplementary Table S1: List of candidate genes retrieved and compared between golden langur and capped langur.** ASIP contained missing nucleotide data from codons 1-75, and hence information from codons 75-132 that code for the functional region of the protein (PDB:2KZA)

| **Sr. No** | **Candidate gene abbreviation** | **Gene Name** | **Substitutions observed between golden and capped langurs** |
| --- | --- | --- | --- |
| 1 | MC1R | Melanocortin-1 Receptor | R67Q, T137A, V188I |
| 2 | ASIP | Agouti Signalling Protein (codon 75-132) | None |
| 3 | POMC | Pro-opiomelanocortin | None |
| 4 | TYR | Tyrosinase | H285R, M483T |
| 5 | TYRP1 | Tyrosinase-like protein 1 | None |
| 6 | ATRN | Attractin | N367T |
| 7 | SLC45A2 | Solute carrier family 45 member 2 | A8V, D263G |
| 8 | SLC24A5 | Solute carrier family 24 member 5 | A21T |
| 9 | OCA2 | Oculocutaneous Albinism type 2 | T22A, P77S, D129E, M722T |
| 10 | MITF | Melanocyte-inducing transcription factor | None |
| 11 | MLPH | Melanophilin | C254Y, N439D |
| 12 | MFSD12 | Major facilitator superfamily domain containing 12 | None |
| 13 | KITLG | KIT ligand | None |
| 14 | EDN3 | Endothelin 3 | None |
| 15 | CORIN | Corin, serine peptidase | R354H, K371E, Q426R |
| 16 | GNAS | Guanine nucleotide-binding protein subunit alpha-1 (stimulatory) | None |
| 17 | GNB1 | Guanine nucleotide-binding protein subunit beta-1 | None |
| 18 | GNG2 | Guanine nucleotide-binding protein subunit gamma-2 | None |

**Supplementary Table S2:** A list of all simulated MC1R systems

| **Sr. No** | **System Name** | **Simulation Time (ns)** |
| --- | --- | --- |
| 1 | MC1R (Capped Langur) | 800 |
| 2 | MC1R (Golden Langur) | 800 |
| 3 | MC1R-G-protein (Capped Langur) | 800 |
| 4 | MC1R-G-protein (Golden Langur) | 800 |
| 5 | MC1R-αMSH (Capped Langur) | 800 |
| 6 | MC1R-αMSH (Golden Langur) | 800 |
| 7 | MC1R-ASIP (Capped Langur) | 800 |
| 8 | MC1R-ASIP (Golden Langur) | 800 |

**Supplementary Table S3: In silico functional impact predictions for non-synonymous substitutions across pigmentation candidate genes in golden langur.** Combined Annotation Dependent Depletion (CADD) scores were retrieved via ProtVar; values > 15 indicate potentially deleterious amino acid substitutions. SIFT scores <= 0.05 predict deleterious effects on protein function. Predictions based on < 10 SIFT representative sequences are low-confidence due to limited sequence alignment depth.

| **Sr.No** | **Candidate Gene** | **Mutation in *T. geei*** | **Fixed/Variable in all *T. geei* sequences** | **CADD Score (ProtVar)** | **SIFT Score** | **SIFT Representative Sequences** | **Inference** |
| --- | --- | --- | --- | --- | --- | --- | --- |
| 1 | MC1R | R67Q | Fixed | 22.9 | 0.05 | 80 | Best candidate mutation. Affects protein function, highest confidence, found in literature |
| 2 | MC1R | T137A | Fixed | 20.4 | 1 | 80 | Contrasting SIFT and CADD results- indeterminable |
| 3 | MC1R | V188I | Fixed | 15.4 | 0.07 | 79 | Contrasting SIFT and CADD results- indeterminable |
| 4 | ATRN | N367T | Fixed | 18 | 0.01 | 15 | Affects protein function but has lower support compared to MC1R |
| 5 | OCA2 | T22A | Fixed | 1 | 0.55 | 3 | Tolerated and benign, low support for SIFT |
| 6 | OCA2 | P77S | Fixed | 15.2 | 1 | 2 | Tolerated but could have some functional impact |
| 7 | OCA2 | D129E | Variable | 7 | 0.05 | 3 | Variable in *T. geei*, thus unlikely to cause colour change |
| 8 | OCA2 | M722T | Fixed | 9.7 | 0.27 | 9 | Tolerated and benign, low support for SIFT |
| 9 | SLC24A5 | A21T | Fixed | 1.6 | 0.85 | 3 | Tolerated and benign, low support for SIFT |
| 10 | MLPH | C254Y | Fixed | 0.2 | 0 | 2 | Predicted with very low confidence; must not have any effects |
| 11 | MLPH | N439D | Variable | 0.3 | 0.7 | 2 | Variable in *T. geei*, thus unlikely to cause colour change |
| 12 | SLC45A2 | A8V | Variable | 7.5 | 0.49 | 3 | Variable in *T. geei*, thus unlikely to cause colour change |
| 13 | SLC45A2 | D263G | Fixed | 13 | 0.08 | 5 | Tolerated and benign, low support for SIFT |
| 14 | TYR | H285R | Fixed | 0.1 | 0.88 | 18 | Tolerated and benign, low support for SIFT |
| 15 | TYR | M483T | Fixed | 14.7 | 0.02 | 13 | Lower support for altering protein function compared to MC1R |
| 16 | CORIN | R354H | Variable | 24.1 | 0.11 | 33 | Variable in *T. geei*, thus unlikely to cause colour change |
| 17 | CORIN | K371E | Variable | 26.2 | 0.13 | 33 | Variable in *T. geei*, thus unlikely to cause colour change |
| 18 | CORIN | Q426R | Fixed | 14.1 | 0.13 | 21 | Tolerated and benign; predicted with high support for SIFT |

**Supplementary Table S4: Selection constraints on sites in the primate MC1R (unmarked) alignment**

| **Selection test** | **Positively selected sites** | **Negatively selected sites** | **Significance** |
| --- | --- | --- | --- |
| FUBAR (pervasive selection) | 2 | 128 | P>0.9 |
| MEME (unmarked) (episodic selection) | 18 | NA | p<0.1 |

**Supplementary Table S5: PAML branch-site model (BSM) analysis of positive selection on the foreground branch.** Parameters include the number of parameters (np), log-likelihood values (Ln L), site class proportions, and ω ratios (dN/dS) for Model A and the Model A null. The likelihood ratio test (LRT) comparing Model A vs. Model A null was not statistically significant (p=0.57). Potentially positively selected sites identified under Model A, along with their Bayes Empirical Bayes (BEB) posterior probabilities, are listed.

| **Branch site model (BSM)** | | | | | | | | | |  |
| --- | --- | --- | --- | --- | --- | --- | --- | --- | --- | --- |
| **Model** | **np** | **Ln L** | **Estimates of parameters** | | | | | **Model compared** | **LRT P-value** | **Positive sites** |
| **Model A** | 656 | -11835.170595 | Site class | 0 | 1 | 2a | 2b | Model A vs.Model A null | 0.569785224 | 67 R 0.883,95 T 0.874,137 A 0.879,168 I 0.875,188 V 0.876 |
|  |  |  | Proportion | 0.00000 | 0.0000 | 0.91555 | 0.08445 |  |  |  |
|  |  |  | ω0 | 0.11203 | 1.0000 | 0.11203 | 1.00000 |  |  |  |
|  |  |  | ω1 | 0.11203 | 1.0000 | 1.09025 | 1.09025 |  |  |  |
| **Model A null** | 655 | -11835.332116 | 1 |  |  |  |  |  |  | Not Allowed |

**Supplementary Table S6: Physicochemical amino acid properties under positive selection between golden langur and capped langur.** TreeSAAP analysis of structural and chemical properties driving positive selection across three candidate codon positions (67, 137, and 188). Only significant properties (p < 0.05, Z >= 1.645) are listed. Magnitude categories range from 1 (most conservative) to 8 (most radical). Accuracy class estimates for each TreeSAAP property are defined by {McClellan, 2010 #52}.

| **Codon Position** | **Affected Property** | **Symbol** | **Magnitude Category** | **Significance Level** | **Z score** | **Change Type** | **McClellan & Ellison Accuracy** |
| --- | --- | --- | --- | --- | --- | --- | --- |
| 67 | Compressibility | *Km* | 5 | p < 0.01 | 2.588 | Moderate | > 85% (87.4%) |
|  | Isoelectric point | *pH* | 7 | p < 0.05 | 1.961 | Radical | > 85% (99.8%) |
|  | Mean r.m.s. fluctuation displacement | *F* | 1 | p < 0.05 | 1.907 | Conservative | > 85% (94.6%) |
|  | Surrounding hydrophobicity | *Hp* | 2 | p < 0.05 | 1.887 | Conservative | > 85% (87.2%) |
| 137 | Compressibility | *Km* | 5 | p < 0.01 | 2.588 | Moderate | > 85% (87.4%) |
|  | Mean r.m.s. fluctuation displacement | *F* | 1 | p < 0.05 | 1.907 | Conservative | > 85% (94.6%) |
|  | Surrounding hydrophobicity | *Hp* | 2 | p < 0.05 | 1.887 | Conservative | > 85% (87.2%) |
| 188 | Equilibrium constant (ionisation of COOH) | *pK'* | 8 | p < 0.05 | 1.667 | Radical | > 85% (91.2%) |
|  | Mean r.m.s. fluctuation displacement | *F* | 1 | p < 0.05 | 1.907 | Conservative | > 85% (94.6%) |
|  | Surrounding hydrophobicity | *Hp* | 2 | p < 0.05 | 1.887 | Conservative | > 85% (87.2%) |

**Supplementary Table S7: Pairwise co-evolution of candidate sites in the *MC1R* gene.**

Posterior probabilities calculated via Bayesian Graphical Model (BGM) and PHACE co-evolutionary correlation scores. Analysis is filtered to display site pairs meeting the significance threshold of P >= 0.5 for non-directional BGM interaction (P [Site 1 <–> Site 2]). Directional BGM probabilities quantify the likelihood of substitution at Site 1 driving substitution at Site 2 (->) versus the reverse (Site 2 ->Site 1). Individual and shared lineage substitution counts ("subs") are provided. Higher PHACE correlation scores (approaching 1.0) reflect stronger inferred co-evolutionary coupling.

| **Site 1** | **Site 2** | **BGM P [Site 1 –> Site 2]** | **BGM P [Site 2 –> Site 1]** | **BGM P [Site 1 <–> Site 2]** | **Site 1 subs** | **Site 2 subs** | **Shared subs** | **PHACE Correlation Score** |
| --- | --- | --- | --- | --- | --- | --- | --- | --- |
| 15 | **137** | 0.69 | 0.27 | 0.95 | 2 | 4 | 2 | 0.28448565 |
| 25 | **188** | 0.27 | 0.4 | 0.67 | 4 | 4 | 2 | 0.074377501 |

**Supplementary File S1: Dataset table (Excel file)**

**Supplementary File S2: Complete MC1R gene tree for primates (.nwk file)**

**Supplementary File S3: PhyloP (unmarked) scores for each nucleotide site in the primate MC1R alignment. (Excel file)**
